# Targeting astrocytic TGF-β signaling ameliorates age-associated metabolic dysfunction and Alzheimer’s disease-like pathology

**DOI:** 10.64898/2026.12.09.772592

**Authors:** Yang Li, Huijuan Chang, Sooryateja Srivatsa, Yuxin Jin, Lingye Kong, Ning Zhang, Mingze Li, Brendan Xue, Wanli Smith

## Abstract

Brain aging is accompanied by cognitive decline and amyloid-β (Aβ) accumulation, but the upstream drivers remain unclear. Here, we investigated whether elevated astrocytic transforming growth factor-β (TGF-β) signaling contributes to age-related cognitive impairment, amyloid pathology, and metabolic dysfunction. In aged mice, intracerebroventricular infusion of the TGF-β-neutralizing antibody 1D11 reduced SMAD2/3 phosphorylation, improved locomotion and memory, increased c-Fos expression, and lowered cortical and hippocampal Aβ deposition and Aβ40/42 levels. Aged brains showed increased SMAD2/3 occupancy at the *BACE1* promoter, linking TGF-β signaling to amyloidogenic amyloid precursor protein (APP) processing. Human hippocampal transcriptomics and mouse brain immunostaining identified astrocytes as a major site of age-associated TGF-β pathway activation, marked by elevated TGF-β receptor type II (TβRII) and pSMAD2/3. Astrocyte-specific TβRII knockout improved cognition and reduced Aβ accumulation in aged mice. Both 1D11 treatment and astrocytic TβRII deletion restored glucose consumption, lactate production, and ATP levels. In primary mouse astrocytes, TGF-β dose-dependently impaired glucose uptake, ATP production, and mitochondrial complex I activity while increasing reactive oxygen species; the TGF-β receptor inhibitor SB431542 rescued these defects. Together, these findings demonstrate that elevated astrocytic TGF-β signaling disrupts brain energy metabolism and promotes cognitive decline and Aβ accumulation during aging, representing a potential therapeutic target.

## Introduction

Aging is a primary risk factor for neurodegenerative disorders, including Alzheimer’s disease (AD), and is accompanied by progressive alterations in brain metabolism, cellular homeostasis, and neuronal function^1–6^. Although age-related brain abnormities have been attributed to neuronal dysfunction, increasing evidence suggest the importance of non-neuronal cells, particularly astrocytes, in maintaining brain homeostasis and supporting neuronal activity^7–9^. Astrocytes as known to regulate neuronal function through metabolic coupling, neurotransmitter clearance, antioxidant defense, and modulation of synaptic activity. Astrocytes play a critical role in maintaining brain energy homeostasis by regulating glucose utilization and supplying metabolic substrates, notably lactate, to neurons^10–12^. Age-associated astrocytic dysfunction may likewise reduce neuronal metabolic support and increase vulnerability to induce cognitive decline and neurodegeneration.

TGF-β is a multifunctional cytokine that regulates neuronal function, cellular homeostasis, and energy metabolism through TGF-β II receptor (TβRII)-mediated signaling^13–17^. Dysregulated TGF-β signaling has been implicated in brain aging and AD^13,14,18,19^. TGF-β levels increase with age in the serum and brain of both mice and humans^20–23^ and are elevated in the cerebrospinal fluid and postmortem brain tissue of AD patients^20–24^. Transgenic TGF-β overexpression induces AD-like cerebrovascular pathology and enhances APP processing and Aβ generation^25,26^, and increased TGF-β signaling has been associated with amyloid deposition and cerebral amyloid angiopathy^24,27^. However, TGF-β can exert either protective or detrimental effects depending on cellular context and disease stage^28^. Within the central nervous system, astrocytes are a major source of TGF-β and can both produce and respond to it through autocrine and paracrine mechanisms^14,29,30^. TGF-β expression and signaling increase in astrocytes during aging, whereas expression in other brain cell types may decline^13,14^, and astrocytes from aged animals secrete more TGF-β than those from young animals^14^, suggesting astrocytes may be an important source of the age-related increase in brain TGF-β signaling. Whether elevated astrocytic TGF-β signaling alters age-related metabolic dysfunction and cognitive decline, however, remains poorly understood.

Astrocytes are essential regulators of cerebral energy metabolism^31–35^. Through glucose uptake and glycolysis, they generate substrates, particularly lactate, that meet neuronal energy demands, and impaired astrocytic glucose metabolism may compromise neuronal energy supply and contribute to cognitive dysfunction^36,37^. Mitochondrial dysfunction and oxidative stress are likewise closely associated with brain aging and AD^6,38,39^. Mitochondria are essential for adenosine triphosphate (ATP) production and redox homeostasis, and impaired mitochondrial function reduces cellular energy availability while increasing reactive oxygen species (ROS) production^38–40^. Despite the established metabolic role of astrocytes, the signaling pathways responsible for age-associated astrocytic metabolic dysfunction remain incompletely understood. In particular, it is unknown whether excessive TGF-β signaling directly disrupts astrocytic glucose metabolism, mitochondrial function, and energy homeostasis.

Aging is also associated with increased Aβ accumulation, a major pathological hallmark of AD^41,42^. Aβ peptides, including Aβ40 and Aβ42, are generated by sequential cleavage of APP, initiated by β-site APP-cleaving enzyme 1 (BACE1) and followed by γ-secretase processing. Increased BACE1 expression and activity promote amyloidogenic APP processing and Aβ accumulation^43–45^. Although several signaling pathways have been implicated in BACE1 regulation^46,47^, how age-associated signaling changes influence BACE1 transcription remains unclear. Canonical TGF-β signaling activates SMAD2/3, which regulate gene expression by binding to specific promoter regions^48,49^, but whether enhanced TGF-β/SMAD2/3 signaling is linked to *BACE1* promoter regulation during brain aging has not been explored. Given the roles of astrocytes in metabolic support and brain homeostasis, dysregulated astrocytic TGF-β signaling may contribute to both metabolic impairment and Aβ accumulation during aging. Thus, in this study, we investigated the role of astrocytic TGF-β signaling in age-associated cognitive and metabolic dysfunction using TGF-β-antibody-mediated neutralization, a genetic knockout of astrocytic TβRII mouse model, and primary mouse astrocyte cultures. These findings demonstrated that elevated astrocytic TGF-β signaling disrupts brain energy metabolism and induces cognitive decline and Aβ accumulation during aging. Targeting astrocytic TGF-β signaling may be a potential therapeutic target for aging intervention.

## Results

### Inhibition of TGF-β signaling by the neutralizing antibody 1D11 attenuates age-related cognitive decline in mice

To investigate the contribution of TGF-β signaling to age-associated cognitive dysfunction, 2-month-old (young) and 22-month-old (aged) male mice received continuous intracerebroventricular (i.c.v.) infusion of the pan-TGF-β-neutralizing antibody 1D11 or the isotype control antibody 13C4 for 4 weeks (Figure 1A). Western blot analysis showed significantly reduced SMAD2/3 phosphorylation (pSMAD2/3) in the brains of 1D11-treated mice relative to 13C4-treated controls (Figure S1), indicating significantly suppression of TGF-β signaling. Aged mice displayed reduced locomotor activity with a shorter total travel distance comparing to young mice; whereas 1D11 treatment partially restored this deficit (Figure 1B). In the open field tests, aged mice spent less time exploring the central zone, which was increased by 1D11 treatment (Figure 1C). Aged mice displayed severe cognitive impairment compared with young mice as measured by spontaneous alternation, the discrimination index, and the novel location recognition tests. These deficits were significantly attenuated by treatment with 1D11 (Figures 1D-1F) but did not change by 13C4 control IgG. We further examined neuronal activity by c-Fos immunostaining and found that c-Fos immunoreactivity was reduced in aged mice compared with young control mice, while 1D11 treatment (Figures 1G and 1H) partially restored this change compared with 13C4 control group. Together, these results indicate that inhibition of TGF-β signaling ameliorates age-associated behavioral and cognitive impairments in aged mice.

**Figure 1.**
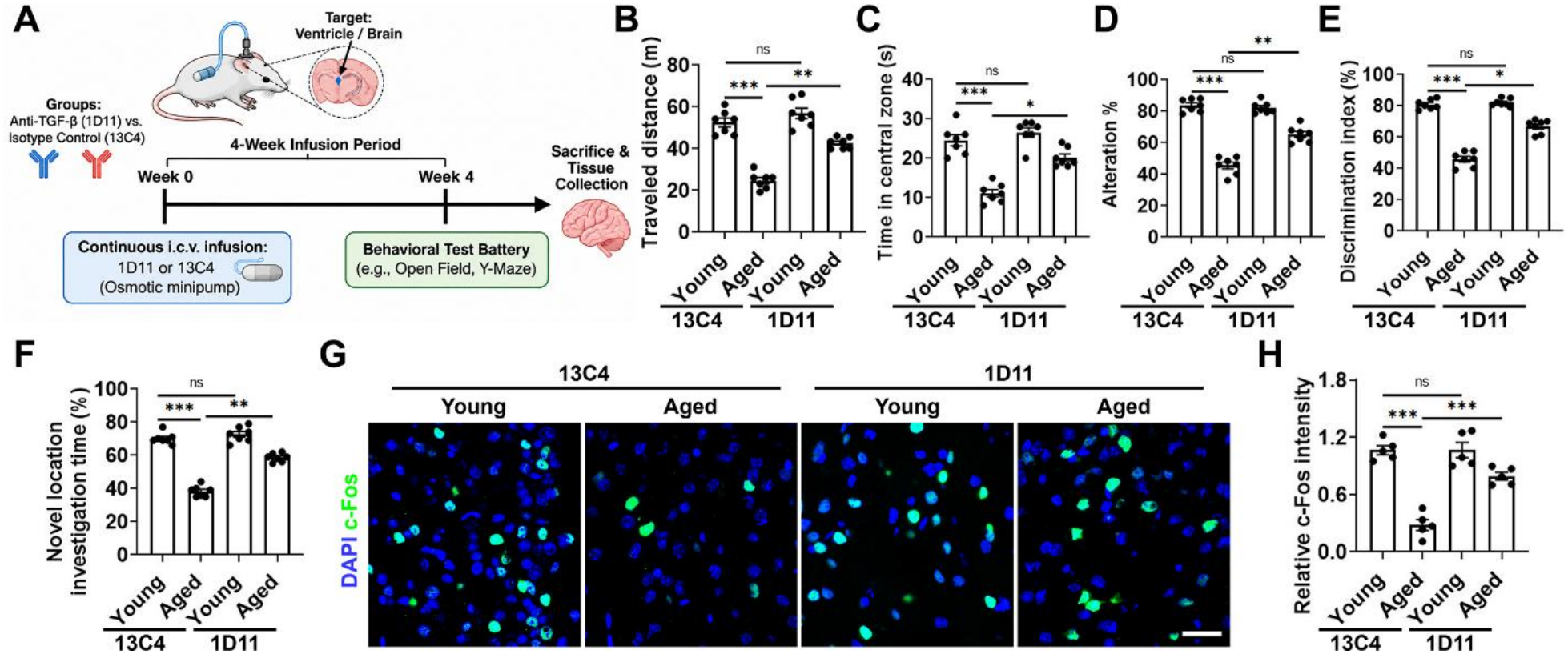
Inhibition of TGF-β signaling by its antibody, 1D11 attenuates age-related cognitive decline in mice. (**A**) Schematic illustration of the experimental design. Young (2 months) and aged (22 months) male mice received continuous intracerebroventricular (i.c.v.) infusion of the TGF-β-neutralizing antibody, 1D11 or the isotype control antibody, 13C4 via osmotic minipumps for 4 weeks, followed by behavioral testing and tissue collection. (**B**-**F**) Behavioral assessments, including total distance traveled in the open-field test (**B**), time spent in the center zone of the open field (**C**), spontaneous alternation in the Y-maze test (**D**), discrimination index in the novel object recognition test (**E**), and investigation of the novel location in the novel location recognition test (**F**). n=7 per group. (**G**) Representative immunofluorescence images of c-Fos expression in brain sections from young and aged mice treated with 13C4 or 1D11. Nuclei were stained with DAPI. (**H**) Quantification of relative c-Fos fluorescence intensity. n=5 per group. Data are presented as mean ± SEM. Statistical significance was determined by two-way ANOVA. ns, not significant; \**p* < 0.05, \*\**p* < 0.01, and \*\*\**p* < 0.001.

### Aging-induced brain Aβ deposition is associated with activation of TGF-β signaling pathway

To explore the relationship among brain aging, TGF-β signaling, and amyloid pathology, we performed anti-Aβ immunostaining of brain tissues from young and aged mice. There was a markedly increased Aβ immunoreactivity in the cortex and hippocampus in aged male mice compared with young mice (Figures 2A-2D). Consistently, enzyme-linked immunosorbent assay (ELISA) showed significantly elevated levels of both Aβ40 and Aβ42 in the cortex and hippocampus in aged male mice compared with young mice (Figures 2E-2H).

**Figure 2.**
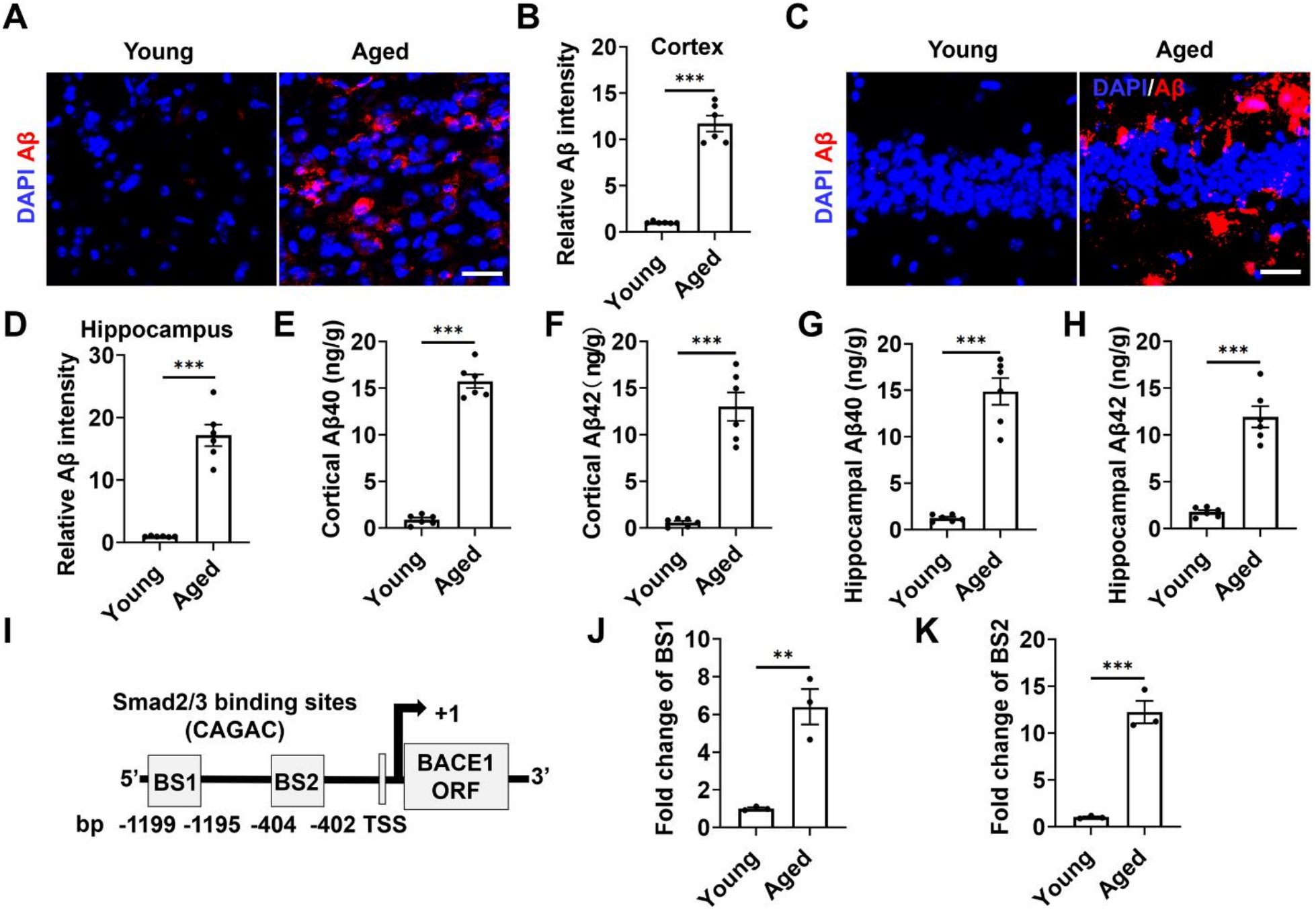
Aging-induced brain Aβ deposition is associated with activation of TGF-β signaling pathway. (**A** and **C**) Representative immunofluorescence images of Aβ in the cerebral cortex (**A**) and hippocampus (**C**) of young and aged mice. Nuclei were stained with DAPI. (**B** and **D**) Quantification of Aβ immunofluorescence intensity in the cerebral cortex (**B**) and hippocampus (**D**). n=6 per group. (**E** and **F**) ELISA quantification of Aβ40 (**E**) and Aβ42 (**F**) levels in the cerebral cortex. n=6 per group. (**G** and **H**) ELISA quantification of Aβ40 (**G**) and Aβ42 (**H**) levels in the hippocampus. n=6 per group. (**I**) Schematic representation of the predicted SMAD2/3-binding sites within the *BACE1* promoter. BS, binding site; TSS, transcription start site; ORF, open reading frame. (**J** and **K**) ChIP-qPCR analysis of SMAD2/3 enrichment at the BS1 (**J**) and BS2 (**K**) regions of the *BACE1* promoter in the brains of young and aged mice. n=3 per group. Data are presented as mean ± SEM. Statistical significance was determined by unpaired Student’s t-test. \*\**p* < 0.01 and \*\*\**p* < 0.001.

BACE1 is a key enzyme to produce Aβ40/Aβ42 by cleavage of amyloidogenic APP protein^43,50^. Interestingly, using bioinformatic analysis tools, we found that SMAD2/3 (key downstream effectors of TGF-β signaling) were linked to BACE1 transcription regulation. Our silico analyses identified two putative SMAD2/3 binding sites^51^ (BS1 and BS2) in the *BACE1* promoter (Figure 2E). To further verify this potential, we performed chromatin immunoprecipitation followed by quantitative PCR (ChIP-qPCR) and found that there was a significantly increased SMAD2/3 occupancy at both binding sites in aged brains compared with young brains (Figures 2I-2K). These findings provide the molecular evidence that brain aging is associated with increased Aβ accumulation and enhanced SMAD2/3 recruitment to the *BACE1* promoter, suggesting a potential mechanism by which age-related activation of TGF-β signaling may promote amyloidogenic APP cleavage and produce more Aβ40/Aβ42.

### TGF-β neutralization by 1D11 antibody reduces Aβ accumulation in the aged brain

TGF-β signaling has been reported to increase during brain aging^20–23,52^, whereas pSMAD2 is nearly undetectable in the brains of 3-month-old mice^52^, indicating low basal activation of TGF-β signaling at this stage. Aging is accompanied by increased cerebral Aβ accumulation^41,42^, raising the possibility that elevated TGF-β signaling contributes to age-associated amyloid pathology. To test this possibility, we treated aged mice with antibody 1D11 or control 13C4 as described in the method. Anti-Aβ immunoassaying assays showed that 1D11 significantly reduced Aβ immunoreactivity in both the cortex and hippocampus in aged mice compared with those 13C4-treated mice (Figures 3A-3D). Consistent with this finding, ELISA revealed significantly lower Aβ40 and Aβ42 levels in cortical and hippocampal tissues of 1D11-treated aged mice compared with those 13C4-treated mice (Figures 3E-3H).

**Figure 3.**
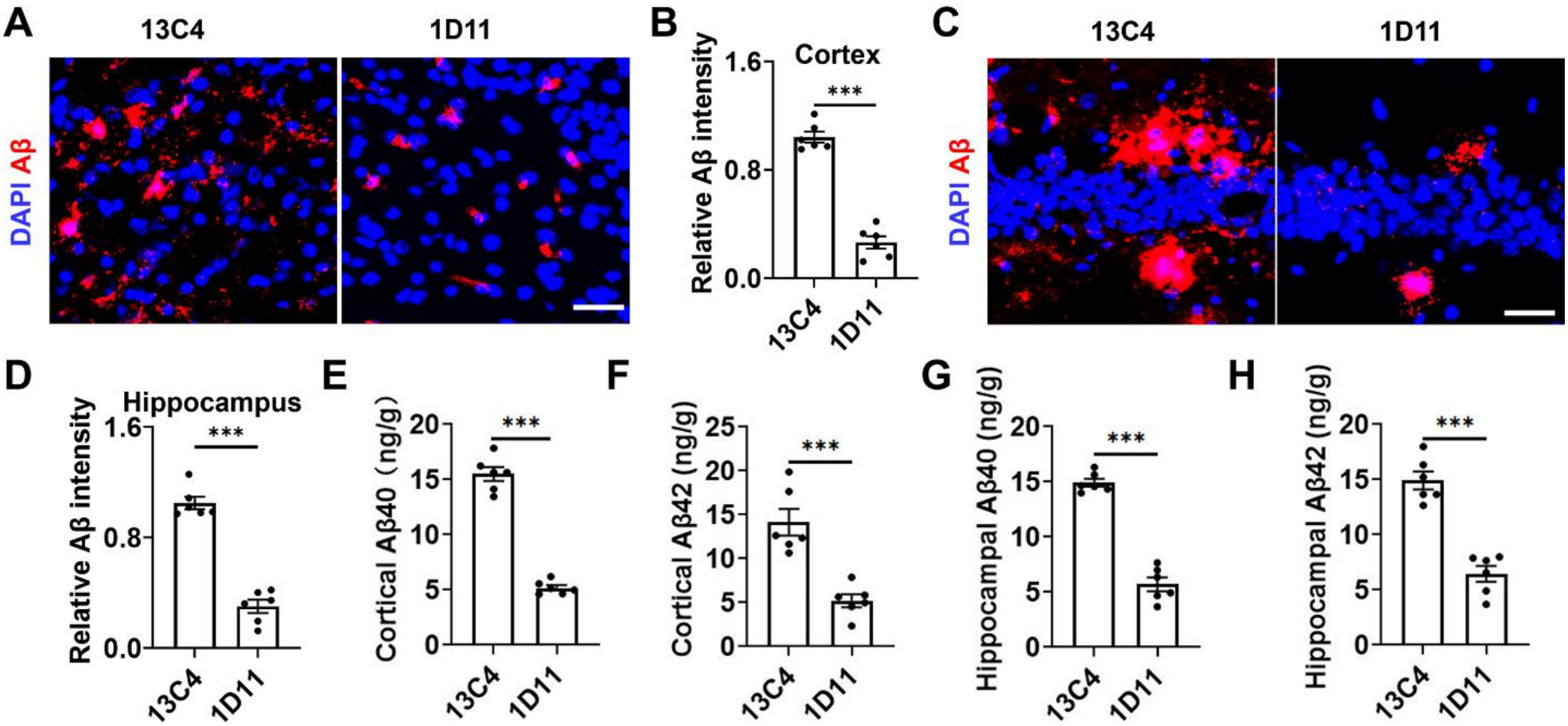
Neutralization of TGF-β by 1D11 antibody attenuates age-associated cerebral Aβ accumulation. (**A** and **C**) Representative immunofluorescence images of Aβ in the cerebral cortex (**A**) and hippocampus (**C**) of aged mice treated with the TGF-β-neutralizing antibody 1D11 or the isotype control antibody 13C4. Nuclei were stained with DAPI. (**B** and **D**) Quantification of Aβ immunofluorescence intensity in the cerebral cortex (**B**) and hippocampus (**D**). n=6 per group. (**E** and **F**) ELISA quantification of Aβ40 (**E**) and Aβ42 (**F**) levels in the cerebral cortex. n=6 per group. (**G** and **H**) ELISA quantification of Aβ40 (**G**) and Aβ42 (**H**) levels in the hippocampus. n=6 per group. Data are presented as mean ± SEM. Statistical significance was determined by unpaired Student’s t-test. \*\*\**p* < 0.001.

### Astrocytic TGF-β signaling is elevated in the aging brain

To identify the cell types underlying age-related transcriptional changes, we performed gene set enrichment analysis (GSEA) on a human hippocampal transcriptomic dataset (GSE278576)^53^. Astrocyte-associated TGF-β signaling-related gene signatures were significantly enriched in aged brains, whereas microglia-associated signatures showed a modest but significant decrease; no significant changes were detected in oligodendrocyte- or neuron-associated signatures (Figures 4A-4D). These results point to prominent transcriptional remodeling of astrocytes during aging. We therefore examined whether astrocytic TGF-β signaling is altered with age. Immunofluorescence showed increased TβRII expression in glial fibrillary acidic protein (GFAP)-positive astrocytes of aged mice compared with young mice (Figures 4E and 4F). Moreover pSMAD2/3 immunoreactivity in GFAP-positive astrocytes was markedly elevated in aged mice (Figures 4G and 4H) as well. Together, these results indicate that brain aging is accompanied by increased astrocytic TβRII expression and activated TGF-β-SMAD2/3 signaling, and astrocyte is a prominent action cell type for age-associated TGF-β pathway activation.

**Figure 4.**
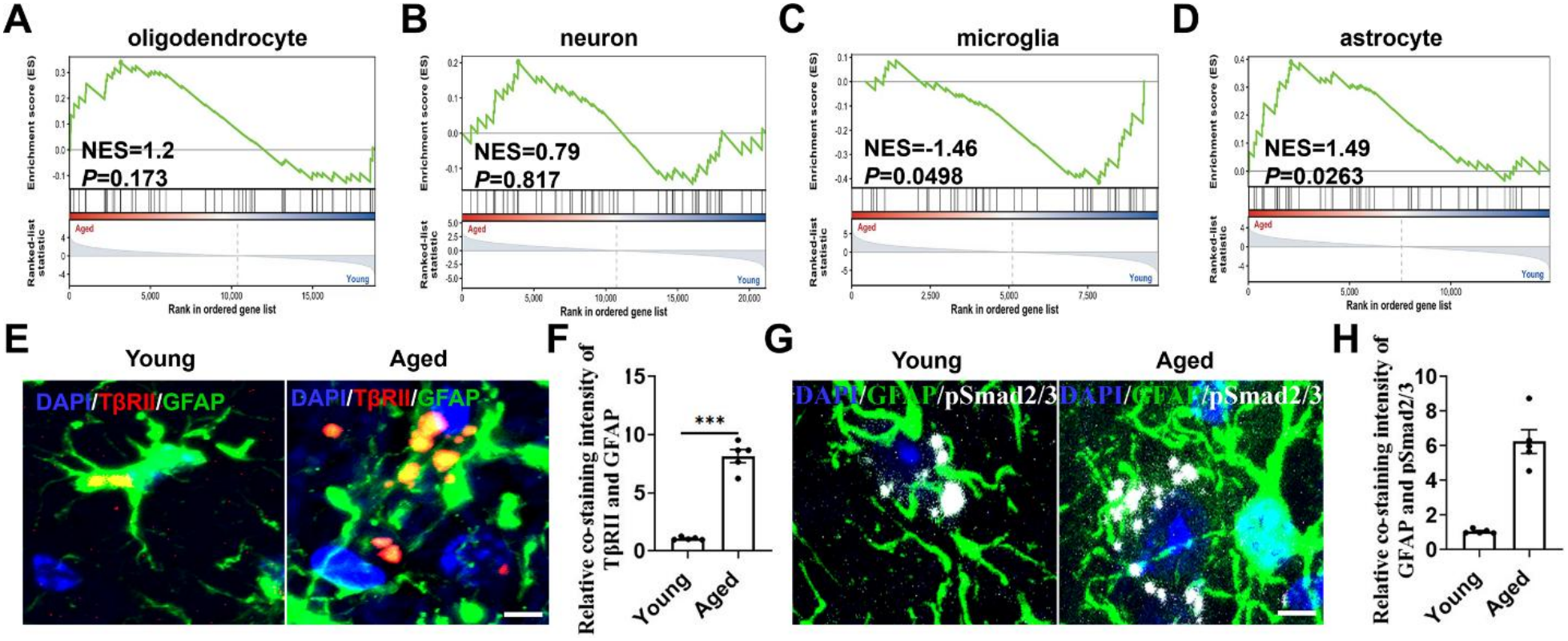
There is an increase of astrocytic TGF-β signaling activation during brain aging. (**A-D**) GSEA of TGF-β signaling-related gene signatures across oligodendrocytes (**A**), neurons (**B**), microglia (**C**), and astrocytes (**D**) using the human brain aging transcriptomic dataset GSE278576. NES, normalized enrichment scores. (**E** and **F**) Representative immunofluorescence images (**E**) and quantification (**F**) of TβRII and GFAP co-localization in young and aged mouse brains as indicated. (**G** and **H**) Representative immunofluorescence images (**G**) and quantification (**H**) of pSMAD2/3 and GFAP co-localization as indicated. Nuclei were counterstained with DAPI. n=5 per group. Data are presented as mean ± SEM. Statistical significance was determined by unpaired Student’s t-test. \*\*\**p* < 0.001.

### Astrocyte-specific TβRII deletion attenuates cognitive impairment and Aβ accumulation in aged mice

To determine whether astrocytic TGF-β signaling contributes to age-associated cognitive impairment and amyloid pathology, we generated tamoxifen-inducible, astrocyte-specific TβRII knockout mice by crossing TβRII-floxed (TβRII^f/f^) mice with Aldh1l1-Cre^ERT2^ mice, which express Cre recombinase specifically in astrocytes upon tamoxifen induction^54^ (hereafter TβRII^KO^). Because TGF-β levels are low in young mouse brains and TGF-β signaling is enhanced in aged brains^52^, we studied 18-month-old TβRII^KO^ mice and age-matched controls (Aldh1l1-Cre^ERT2^) to examine the effects of astrocytic TβRII deletion in the context of brain aging. In males, astrocytic TβRII deletion significantly improved spontaneous alternation, discrimination index, and novel location investigation compared with corn oil-treated controls (Figures 5A-5C), and similar improvements in all three measures were observed in females (Figures 5D-5F). We next asked whether astrocytic TβRII deletion affects cerebral Aβ accumulation. In males, ELISA showed significantly reduced Aβ40 and Aβ42 levels in both the cortex (Figures 5G and 5H) and hippocampus (Figures 5I and 5J) following TβRII deletion. Females likewise showed significantly decreased Aβ40 and Aβ42 levels in the cortex (Figures 5K and 5L) and hippocampus (Figures 5M and 5N). Collectively, these findings provide genetic evidence that astrocytic TGF-β signaling contributes to age-associated cognitive decline and amyloid pathology in both male and female mice.

**Figure 5.**
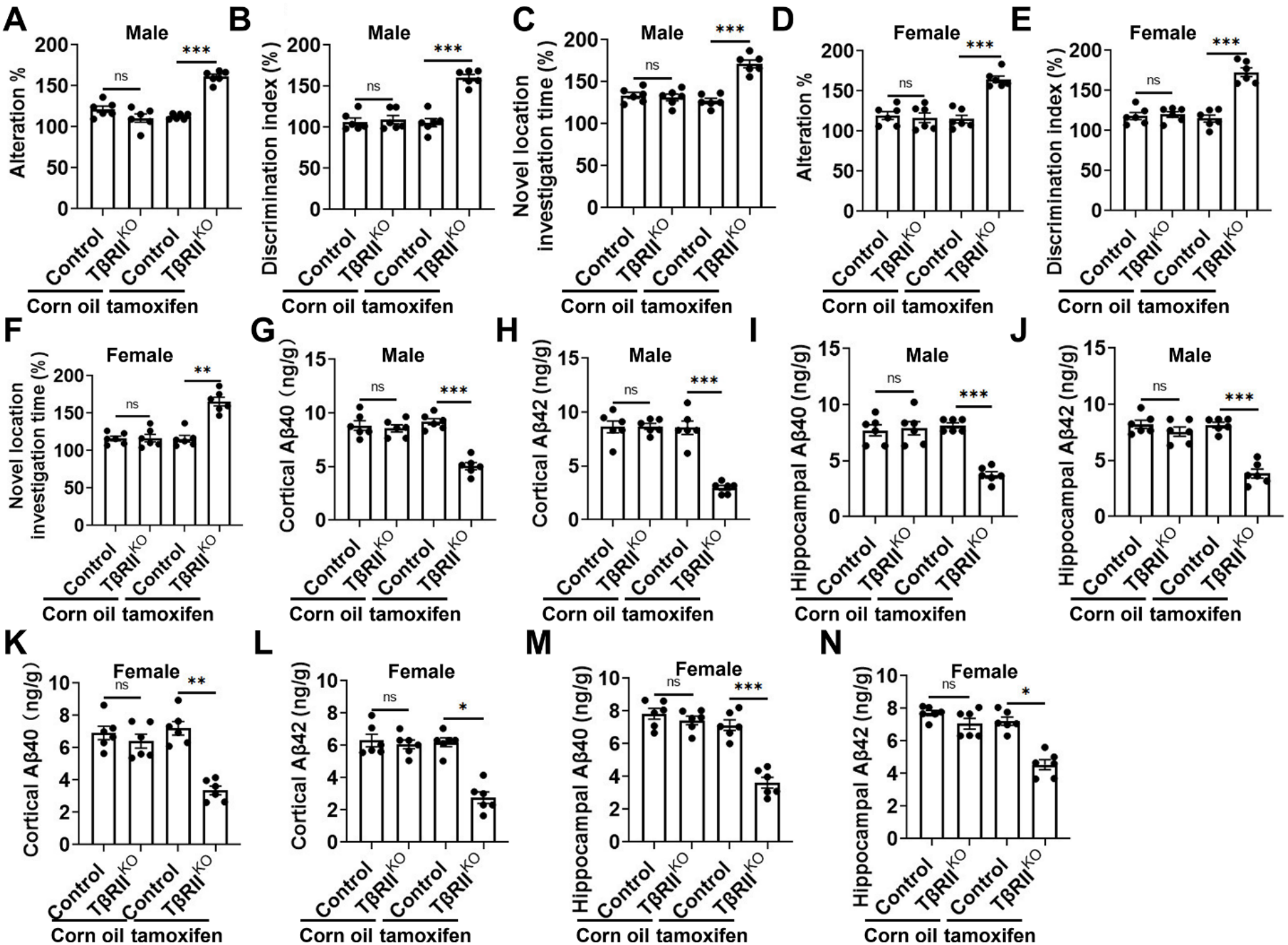
Astrocyte-specific deletion of TβRII attenuates AD-like neuropathology and cognitive decline in aged mice. (**A-C**) Behavioral assessments in 18-month-old male TβRII^KO^ mice and age-matched controls (Aldh1l1-Cre^ERT2^), including spontaneous alternation in the Y-maze test (**A**), discrimination index in the novel object recognition test (**B**), and investigation time in the novel location recognition test (**C**). (**D-F**) Corresponding behavioral assessments in female mice. (**G-J**) ELISA measurements of Aβ40 (**G**) and Aβ42 (**H**) levels in the cerebral cortex and Aβ40 (**I**) and Aβ42 (**J**) levels in the hippocampus of male mice, as indicated. (**K-N**) Corresponding measurements in female mice. Control and TβRII^KO^ mice received corn oil or tamoxifen, respectively, to induce astrocyte-specific TβRII deletion. n=6 per group. Data are presented as mean ± SEM. Statistical significance was determined by two-way ANOVA. ns, not significant; \**p* < 0.05, \*\**p* < 0.01, and \*\*\**p* < 0.001.

### Inhibition of TGF-β signaling restores brain energy metabolism in aged mice

As astrocytes play essential roles in maintaining brain energy homeostasis^31–35^, we investigated whether TGF-β signaling contributes to age-associated metabolic dysfunction. Compared with young mice, aged mice receiving 13C4 showed significantly reduced glucose consumption, lactate levels, and ATP levels, and 1D11 treatment partially restored these metabolic parameters (Figures 6A-6C). These results suggest that excessive TGF-β signaling contributes to impaired brain energy metabolism during aging. To test whether astrocytic TβRII signaling is directly involved, we measured the same parameters following inducible astrocyte-specific TβRII deletion. In male mice, TβRII deletion significantly increased glucose consumption, lactate levels, and ATP levels relative to corn oil-treated controls (Figures 6D-6F), and similar increases were observed in females (Figures 6G-6I).

**Figure 6.**
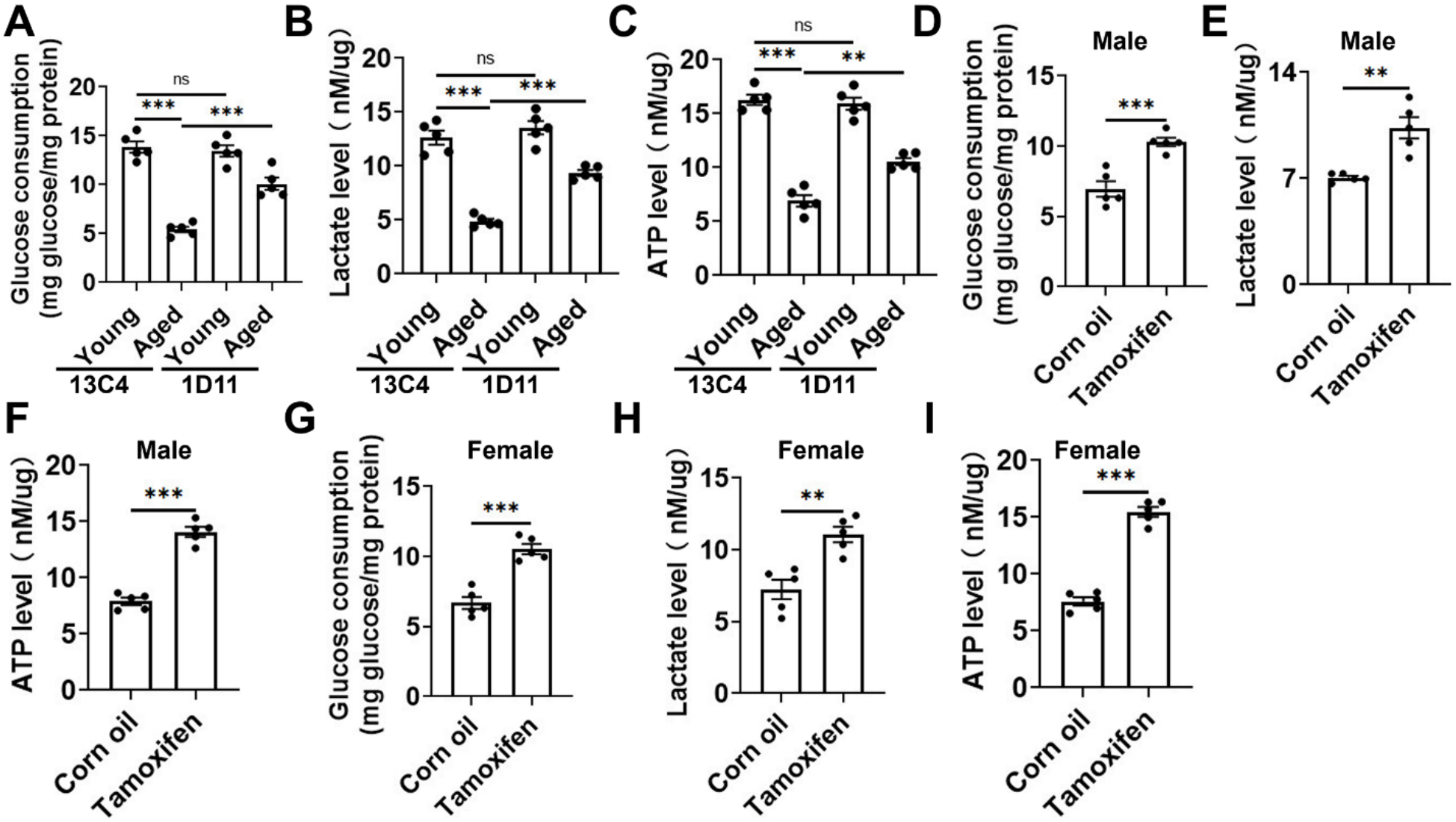
Astrocytic TGF-β hyperactivation disrupts glucose metabolism and cellular energy homeostasis during aging. (**A-C**) Measurements of glucose consumption (**A**), lactate levels (**B**), and ATP levels (**C**) in the brains of young and aged mice treated with the TGF-β-neutralizing antibody 1D11 or the isotype control antibody 13C4. (**D-F**) Measurements of glucose consumption (**D**), lactate levels (**E**), and ATP levels (**F**) in the brains of male mice following tamoxifen-induced astrocyte-specific TβRII deletion. (**G-I**) Corresponding measurements in female mice. TβRII^KO^ mice received corn oil or tamoxifen, respectively. n=5 per group. Data are presented as mean ± SEM. Statistical significance was determined by two-way ANOVA or unpaired Student’s t-test. ns, not significant; \*\**p* < 0.01 and \*\*\**p* < 0.001.

### TGF-β impaired glucose metabolism and mitochondrial function in primary mouse astrocytes

To determine whether TGF-β acts directly on astrocytic metabolism, we treated primary mouse astrocytes with increasing concentrations of recombinant TGF-β and measured glucose uptake, lactate production, ATP levels, mitochondrial complex I activity, and ROS production. TGF-β induced dose-dependent reductions in glucose uptake and lactate production (Figures 7A and 7B), accompanied by a progressive decline in intracellular ATP (Figure 7C). TGF-β also reduced mitochondrial complex I activity in a dose-dependent manner (Figure 7D) and increased intracellular ROS (Figure 7E), indicating impaired mitochondrial function and elevated oxidative stress. To test whether these alterations depend on TGF-β receptor signaling, we used the TGF-β receptor kinase inhibitor SB431542^55^. SB431542 attenuated the TGF-β-induced reductions in glucose uptake and ATP levels (Figures 7F and 7G) and markedly suppressed TGF-β-induced ROS production (Figure 7H). These results indicate that TGF-β directly disrupts glucose metabolism and mitochondrial function in astrocytes through receptor signaling, along with increasing oxidative stress, further supporting a direct role of excessive TGF-β signaling in astrocytic metabolic dysfunction.

**Figure 7.**
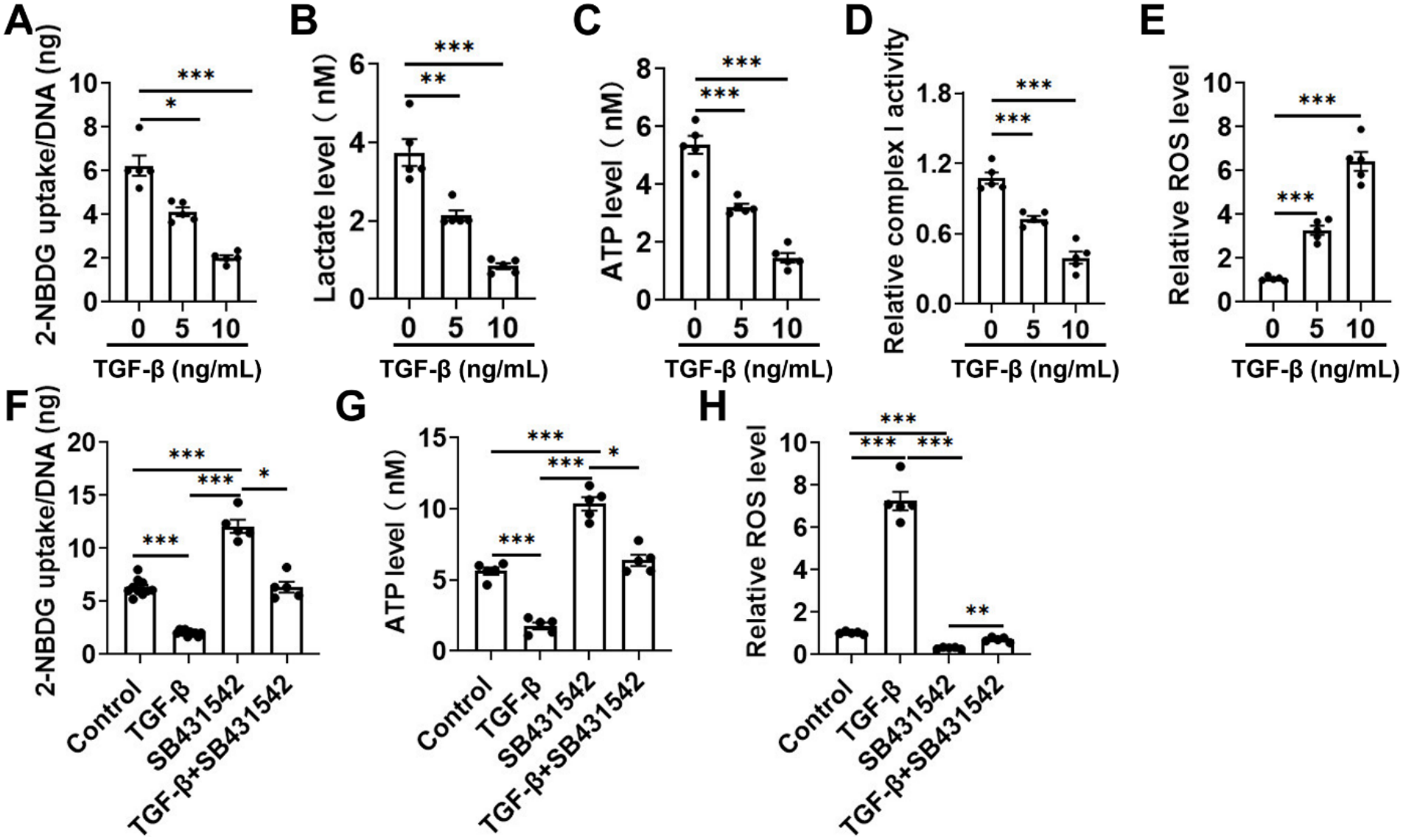
TGF-β stimulation disrupts glucose metabolism and mitochondrial function in primary astrocytes. (**A-E**) Primary mouse astrocytes were treated with recombinant TGF-β (0, 5, or 10 ng/mL) for 24 hours, and glucose uptake (**A**), lactate production (**B**), ATP levels (**C**), mitochondrial complex I activity (**D**), and ROS levels (**E**) were measured, as indicated. (**F-H**) Effects of the TGF-β receptor kinase inhibitor SB431542 (10 µM) on TGF-β-induced changes in glucose uptake (**F**), ATP levels (**G**), and ROS levels (**H**). Astrocytes were treated with PBS, TGF-β, SB431542, or TGF-β plus SB431542. n=5 independent cultures per group. Data are presented as mean ± SEM. The statistical significance of group differences was determined by the two-way ANOVA. \**P* < 0.05, \*\**P* < 0.01; \*\*\**P* < 0.001.

## Discussion

This study identified elevated astrocytic TGF-β signaling as a contributor to age-associated brain dysfunction. In aged mice, TGF-β neutralization with 1D11 reduced SMAD2/3 phosphorylation, improved behavioral measures, reduced cerebral Aβ levels, and partially restored brain energy-related measures. Inducible astrocyte-specific deletion of TβRII likewise improved cognitive performance and reduced Aβ40 and Aβ42 in both male and female mice. In primary mouse astrocytes, TGF-β directly impaired glucose uptake, lactate production, ATP levels, and mitochondrial complex I activity, while increasing ROS; pharmacological inhibition of TGF-β receptor signaling attenuated several of these effects. Finally, we observed increased SMAD2/3 occupancy at the *BACE1* promoter in aged brains, suggesting that elevated TGF-β signaling in aged mice may upregulate Aβ production by BACE1-mediated amyloidogenic APP processing. Together, these findings support a model in which increased astrocytic TGF-β signaling contributes to metabolic dysfunction and amyloid pathology during aging and may and may provide a novel therapeutic target for aging intervention. Astrocytes maintain brain homeostasis through metabolic support, neurotransmitter regulation, antioxidant defense, and modulation of neuronal activity^31–35^. Age-related changes in astrocytic function may therefore affect neuronal integrity and cognition. Our finding of increased TβRII expression and SMAD2/3 activation in GFAP-positive astrocytes indicates that enhanced TGF-β signaling is a prominent feature of the aging brain. This is consistent with reports that age-associated blood–brain barrier (BBB) dysfunction promotes the accumulation of serum albumin in the brain, where it activates astrocytic TGF-β signaling^52^. Albumin-induced TGF-β activation may also promote astrocyte senescence^56^. Although TGF-β is essential for normal brain function, sustained activation may disrupt cellular function and contribute to age-related pathology^1,52,57^. Our finding that astrocyte-specific TβRII deletion improved memory behavioral outcomes in aged male and female mice provide genetic evidence for this view. The enrichment of astrocyte-associated TGF-β pathway signatures in an aged human hippocampal transcriptomic dataset further supports the relevance of TGF-β pathway to human brain aging.

Both systemic central neutralization of TGF-β signaling and astrocyte-specific TβRII deletion improved memory behavioral measures in aged animals. The genetic knockout findings are particularly important because they provide evidence that astrocytic TGF-β signaling alterations contribute to age-associated phenotypes, rather than the effects of 1D11 being attributable solely to signaling in other brain cell types. The improvement in spontaneous alternation, object discrimination, and novel-location investigation suggests benefits across several behavioral domains. However, aged mice also showed reduced locomotor activity, which was partially improved by 1D11. The behavioral results are consistent with improved cognitive function and general physiological activities.

A second major finding is that inhibition of TGF-β signaling reduced Aβ accumulation in aged mice. Both 1D11 treatment and astrocyte-specific TβRII deletion lowered Aβ40 and Aβ42 in cortical and hippocampal tissue, suggesting that TGF-β signaling is involved in age-associated amyloid pathology. Astrocytes contribute to Aβ homeostasis through uptake, intracellular degradation, and clearance^58,59^; however, whether TGF-β signaling influences these processes or directly regulates Aβ production remains unclear. We also found increased SMAD2/3 occupancy at two predicted sites in the BACE1 (an Aβ-peptide production enzyme) promoter in aged brains, raising the possibility that enhanced TGF-β signaling promotes amyloidogenic APP processing through transcriptional regulation of BACE1. Consistent with this idea, a previous study showing that TGF-β may regulate APP expression through SMAD-dependent transcription in astrocytes^26^ rather than altering Aβ clearance. Our ChIP-qPCR measurements further validated the binding between SMAD2/3 protein and *BACE1* promoter regions. Whether astrocytic TGF-β signaling alters BACE1 expression or activity and whether alters Aβ in other types of brain cells remains further investigation.

The metabolic findings suggest that TGF-β signaling may also contribute to age-related reductions in brain energy availability. Aged mice had lower glucose consumption, lactate levels, and ATP levels than young mice, and these measures were partially restored by 1D11 treatment. Astrocyte-specific TβRII deletion similarly increased these metabolic measures in aged mice of both sexes. In cultured primary astrocytes, TGF-β reduced glucose uptake and lactate production and lowered ATP levels, supporting a direct effect on astrocyte metabolism. TGF-β also reduced mitochondrial complex I activity and increased ROS, consistent with impaired mitochondrial function and altered redox balance. The effects of SB431542 further support the involvement of TGF-β receptor-mediated signaling in in age-associated metabolic dysfunction. Astrocytes normally take up and metabolize glucose and can supply lactate to neurons^31–35^, so impaired astrocytic glucose utilization could reduce metabolic support for neuronal activity^60–62^. The increase in c-Fos immunoreactivity after 1D11 treatment is consistent with improved neuronal activation. The cultured-astrocyte experiments provided complementary evidence for direct effects of TGF-β signaling on astrocytes, supporting a cell-autonomous effect on astrocytic metabolism. Further studies are needed to determine how TGF-β-linked astrocytic changes alters neuronal energy availability and circuit function *in vivo*.

Mitochondrial dysfunction may be an additional mechanism by which excessive TGF-β signaling compromises astrocytic energy metabolism. TGF-β has been reported to impair mitochondrial bioenergetics in a cell-type-dependent manner. In pulmonary arterial endothelial cells, it reduces complex I activity and respiratory capacity, increases mitochondrial ROS, and lowers ATP levels^63^, and in human CD4+ T cells it suppresses mitochondrial respiration and ATP synthase activity^64^. Consistent with these reports, TGF-β reduced complex I activity and increased ROS production in primary astrocytes. TGF-β reduced complex I activity and ATP production, and increased ROS production in primary astrocytes. These changes are consistent with impaired mitochondrial bioenergetics and redox homeostasis. Treatment of TGF-β receptor inhibitor, SB431542 significantly attenuated these TGF-β-induced mitochondrial abnormalities, supporting a TGF-β receptor-mediated mechanism. These findings also consistent with in vivo results from astrocytic TβRII-knockout mice. Collectively, these results suggest that excessive astrocytic TGF-β signaling disrupts both glycolytic metabolism and mitochondrial function, potentially limiting the metabolic support required for neuronal activity and survival during aging.

TGF-β participates in normal cellular homeostasis and can be beneficial under some conditions, whereas sustained or excessive signaling may be detrimental. Our results support a contribution of elevated signaling to pathology in aged mice, but do not imply that TGF-β signaling should be broadly or chronically suppressed. The effects of treatment may depend on age, cell type, disease stage, and the duration or extent of pathway inhibition. The use of both a neutralizing antibody and an inducible astrocyte-specific genetic approach helps address some of these issues, but future studies should define the therapeutic window and assess potential consequences for other TGF-β-dependent functions.

In conclusion, our findings indicate that astrocytic TGF-β signaling is elevated in the aging brain and contributes to cognitive impairment, Aβ accumulation, and altered energy-related measures in aged mice. The direct effects of TGF-β on primary astrocyte metabolism, together with the benefits observed following astrocyte-specific TβRII deletion, support astrocytes as an important action cell type of this pathway. Modulating excessive astrocytic TGF-β signaling may represent a potential strategy for mitigating aspects of age-associated brain dysfunction.

## Materials and methods

### Animals

Young (2-month-old) and aged (22-month-old) male wild-type mice (stock no. 000664), TβRII floxed mice (stock no. 012603), and Aldh1l1-Cre^ERT2^ mice (stock no. 031008) were obtained from The Jackson Laboratory (Bar Harbor, ME, USA). Mice were housed in the Johns Hopkins University (JHU) animal facility under standard laboratory conditions, with controlled temperature and humidity and a 12-h light/dark cycle. Food and water were provided ad libitum. All animal procedures were approved by JHU Institutional Animal Care and Use Committee (IACUC) and conducted in accordance with institutional policies and National Institutes of Health guidelines.

### Tamoxifen treatment

For inducible astrocyte-specific deletion of TβRII (Aldh1l1-Cre^ERT2^;TβRII^f/f^; named TβRII^KO^), mice carrying the conditional TβRII allele and Aldh1l1-Cre^ERT2^ were treated with tamoxifen to induce Cre^ERT2^-mediated recombination. Tamoxifen (Sigma-Aldrich; catalog no. T5648) was dissolved in corn oil to a final concentration of 20 mg/mL by incubation at 37°C overnight with continuous shaking. Mice received intraperitoneal (i.p.) injections of tamoxifen (80 mg/kg) once daily for four consecutive days, starting at 2 months of age, followed by monthly i.p. injections at the same dose^54^ until the experimental endpoint at 18 months of age. Control mice (Aldh1l1-Cre^ERT2^) received an equivalent volume of corn oil vehicle. Cre-mediated recombination was assessed 2 weeks after the final tamoxifen injection. Both male and female mice were included in the conditional gene deletion experiments. Following treatment, mice underwent behavioral testing and were subsequently euthanized for tissue collection and. immunofluorescence staining and biochemical analyses.

### Intracerebroventricular infusion of TGF-β-neutralizing antibody

To pharmacologically inhibit TGF-β signaling in the brain, mice received continuous intracerebroventricular (i.c.v.) infusion of the TGF-β-neutralizing antibody or the isotype-matched control antibody 13C4 for 4 weeks. Both antibodies were obtained from R&D Systems (Minneapolis, MN, USA). Antibodies were diluted in sterile PBS to 0.5 mg/mL and loaded into ALZET osmotic minipumps (model 2004; flow rate 0.25 μL/h), delivering approximately 3 μg/day. Both antibody solutions were prepared at the same concentration in the same vehicle. Pumps were primed in sterile saline at 37 °C overnight before implantation. Mice were anesthetized with isoflurane and placed in a stereotaxic frame. A brain infusion cannula was implanted into the right lateral ventricle at the following coordinates relative to bregma: anteroposterior (AP) -0.3 mm, mediolateral (ML) +1.0 mm, and dorsoventral (DV) -2.5 mm from the skull surface and connected to a subcutaneously placed pump. Analgesic was administered postoperatively, and mice were allowed to recover for 2 days. Behavioral testing was performed after 4 weeks of infusion. Mice were then euthanized, and brain tissues were collected for immunofluorescence and biochemical analyses.

### Behavioral assessments

Behavioral assessments were performed at JHU Animal Behavior Facility to evaluate locomotor activity, exploratory behavior, spatial working memory, and recognition memory. All tests were conducted under standardized environmental conditions, and investigators were blinded to treatment groups whenever applicable. Open field test. Locomotor activity and exploratory behavior were assessed using the open field test. Mice were individually placed in an open-field arena, and their movements were recorded. Total distance traveled and time spent in the central zone were quantified. Y-maze test. Spatial working memory was evaluated using the Y-maze spontaneous alternation task. Mice were placed in one arm and allowed to explore all three arms freely for 15 minutes, and the sequence of arm entries was recorded. A spontaneous alternation was defined as consecutive entries into three different arms. The percentage of spontaneous alternation was calculated as [number of spontaneous alternations/(total arm entries -2)] × 100. Novel object recognition (NOR) test. Recognition memory was assessed using the NOR test. During the familiarization phase, mice were allowed to explore two identical objects for 10 minutes. After a 24-hour retention interval, one object was replaced with a novel object, and mice were allowed to explore for 10 minutes. Exploration was defined as the nose directed toward the object within 2 cm. The discrimination index was calculated as (time exploring the novel object -time exploring the familiar object)/total exploration time. Novel object location (NOL) test. Spatial recognition memory was evaluated using the NOL test. Following familiarization with two identical objects, one object was moved to a novel location. The time spent exploring the objects at the novel and familiar locations was recorded, and the discrimination index was calculated as (time exploring the object in the novel location - time exploring the object in the familiar location)/total exploration time.

### Immunofluorescence staining

Mice were anesthetized with isoflurane and transcardially perfused with ice-cold phosphate-buffered saline (PBS). Brains were collected, post-fixed in 4% paraformaldehyde (PFA), and processed for immunofluorescence staining. Brain sections were incubated with primary antibodies against Aβ (Thermo Fisher Scientific, catalog no. 71-5800; 1:500), TβRII (Thermo Fisher Scientific, catalog no. 701683; 1:300), GFAP (Abcam, catalog no. ab4674; 1:500), pSMAD2/3 (Thermo Fisher Scientific, catalog no. PA5-110155; 1:200), SMAD2/3 (Cell Signaling Technology, catalog no. 5678; 1:1000) or c-Fos (Cell Signaling Technology, catalog no. 2250; 1:500), followed by incubation with appropriate fluorophore-conjugated secondary antibodies (1:1000). Nuclei were counterstained with DAPI (Thermo Fisher Scientific, catalog no. 62248). Fluorescence images were acquired using a confocal microscope. Fluorescence intensity and colocalization were quantified using ImageJ software.

### ChIP-qPCR

SMAD2/3 binding to the *BACE1* promoter in young and aged mouse brains was assessed using the ChIP Kit (Thermo Fisher Scientific, catalog no. 26157), as we previously described^65,66^. Briefly, brain tissue was lysed, and chromatin was immunoprecipitated with an anti-SMAD2/3 antibody (Cell Signaling Technology, catalog no. 5678) or normal IgG as a negative control. Purified DNA was analyzed by qPCR with primers flanking the two putative SMAD2/3 binding sites (BS1 and BS2) in the *BACE1* promoter, which were predicted using VectorNTI, as we previously described^65,66^. Enrichment was calculated relative to input. Primer sequences are provided in Supplementary Table S1.

### Western blot

Brain tissues were homogenized and lysed in RIPA buffer (Thermo Fisher Scientific, catalog no. 89901). Protein concentrations were determined using a bicinchoninic acid (BCA) assay (Thermo Fisher Scientific, catalog no. 23227). Equal amounts (20 μg) of protein were separated by SDS-PAGE using Bio-Rad precast gels and transferred onto polyvinylidene difluoride (PVDF) membranes. Membranes were incubated with primary antibodies as indicated overnight at 4°C, followed by three washes with Tris-buffered saline containing 0.1% Tween-20 (TBST). The membranes were then incubated with corresponding HRP-conjugated secondary antibodies for 1 hour at room temperature. Protein bands were visualized using an enhanced chemiluminescence (ECL) solution (Thermo Fisher Scientific, catalog no. 34580), as we previously described^65–67^.

### Analysis of Aβ40 and Aβ42 levels

Cortical and hippocampal tissues were collected from young and aged mice, TβRII^KO^ mice, and their age-matched controls. Aβ40 (Thermo Fisher Scientific, catalog no. KMB3481) and Aβ42 (Thermo Fisher Scientific, catalog no. KMB3441) levels were measured separately using commercially available ELISA kits according to the manufacturers’ instructions. Aβ40 and Aβ42 concentrations were determined in cortical and hippocampal tissue samples and normalized to total protein concentration.

### Primary astrocyte culture and TGF-β stimulation

Primary astrocytes were isolated from neonatal mouse brains using Mouse Astrocyte Isolation and Culture Kit (Procell System, catalog no. P-CA-705) and maintained in astrocyte culture medium (ScienCell, catalog no. 1801) supplemented with 10% fetal bovine serum (FBS) and antibiotics. To investigate the effects of TGF-β on astrocytic metabolic function, primary astrocytes were treated with recombinant TGF-β (Thermo Fisher Scientific, catalog no. 100-21) at concentrations of 0, 5, or 10 ng/mL for 24 hours. Glucose uptake was assessed using the fluorescent glucose analog 2-(N-(7-nitrobenz-2-oxa-1,3-diazol-4-yl)amino)-2-deoxyglucose (2-NBDG), as we previously described^68–70^. Lactate production and intracellular ATP levels were measured as we previously described^68–70^. Mitochondrial complex I activity was determined using a commercial assay kit (Abcam, catalog no. ab287847), and intracellular ROS levels were measured using a ROS detection assay (Thermo Fisher Scientific, catalog no. 88-5930-74). To determine whether TGF-β-induced metabolic alterations were mediated by TGF-β receptor signaling, primary astrocytes were treated with the TGF-β receptor kinase inhibitor SB431542 (Sigma-Aldrich, catalog no. 616461), either alone or in combination with recombinant TGF-β. Glucose uptake, intracellular ATP levels, and ROS production were subsequently assessed to evaluate the effects of TGF-β receptor inhibition on astrocytic metabolic function.

### Measurement of brain glucose consumption, lactate, and ATP levels

To evaluate age-associated metabolic alterations, cortical and/or hippocampal tissues were collected from young and aged mice treated with either the isotype-matched control antibody 13C4 or the TGF-β-neutralizing antibody 1D11. Glucose consumption (MyBioSource, catalog no. MBS7200879), lactate concentrations (Abcam, catalog no. ab65331), and ATP levels (Abcam, catalog no. ab263882) were measured as we previously described^68–70^. All measurements were normalized to total protein concentration. The same metabolic parameters were evaluated in male and female mice following inducible astrocyte-specific TβRII deletion. Measurements were compared between corn oil-treated control mice and tamoxifen-treated TβRII^KO^ mice.

## Statistical Analysis

Publicly available transcriptomic data from the Gene Expression Omnibus (GEO) dataset GSE278576^53^ were analyzed to investigate age-associated transcriptional changes across brain cell populations, including oligodendrocytes, neurons, microglia, and astrocytes. Gene set enrichment analysis (GSEA) was performed, and normalized enrichment scores (NES) and corresponding *P* values were used to assess the enrichment of cell type-associated gene signatures in aged versus young brains. Experimental data are presented as mean ± standard error of the mean (SEM). Statistical analyses were performed using GraphPad Prism 9. Comparisons between two groups were performed using an unpaired, two-tailed Student’s t-test. Experiments involving two independent variables were analyzed using two-way analysis of variance (ANOVA), followed by appropriate multiple-comparison tests. A *P* value < 0.05 was considered statistically significant. Significance levels are indicated as follows: ns, not significant; \**P* < 0.05; \*\**P* < 0.01 and \*\*\**P* < 0.001.

## Author Contributions

The study was conceived and designed by Yang Li and Wanli Smith. Yang Li, Huijuan Chang, SooryaTeja Srivatsa, Yuxin Jin, Lingye Kong, Ning Zhang Mingze Li, and Brenda Xue performed experiments, analyzed data, and maintained the mouse colonies. Yang Li and Wanli Smith wrote and revised the manuscript.

## Data and code availability

Data can be made available upon request by following the Johns Hopkins University and NIH policy.

## Acknowledgments

This work was supported by grants from the National Institute on Aging (NIA, R01AG089247) and the National Institute of Neurological Disorders and Stroke (NINDS, R01NS119208 and R01NS120879), awarded to Wanli Smith.

## Graphical abstract

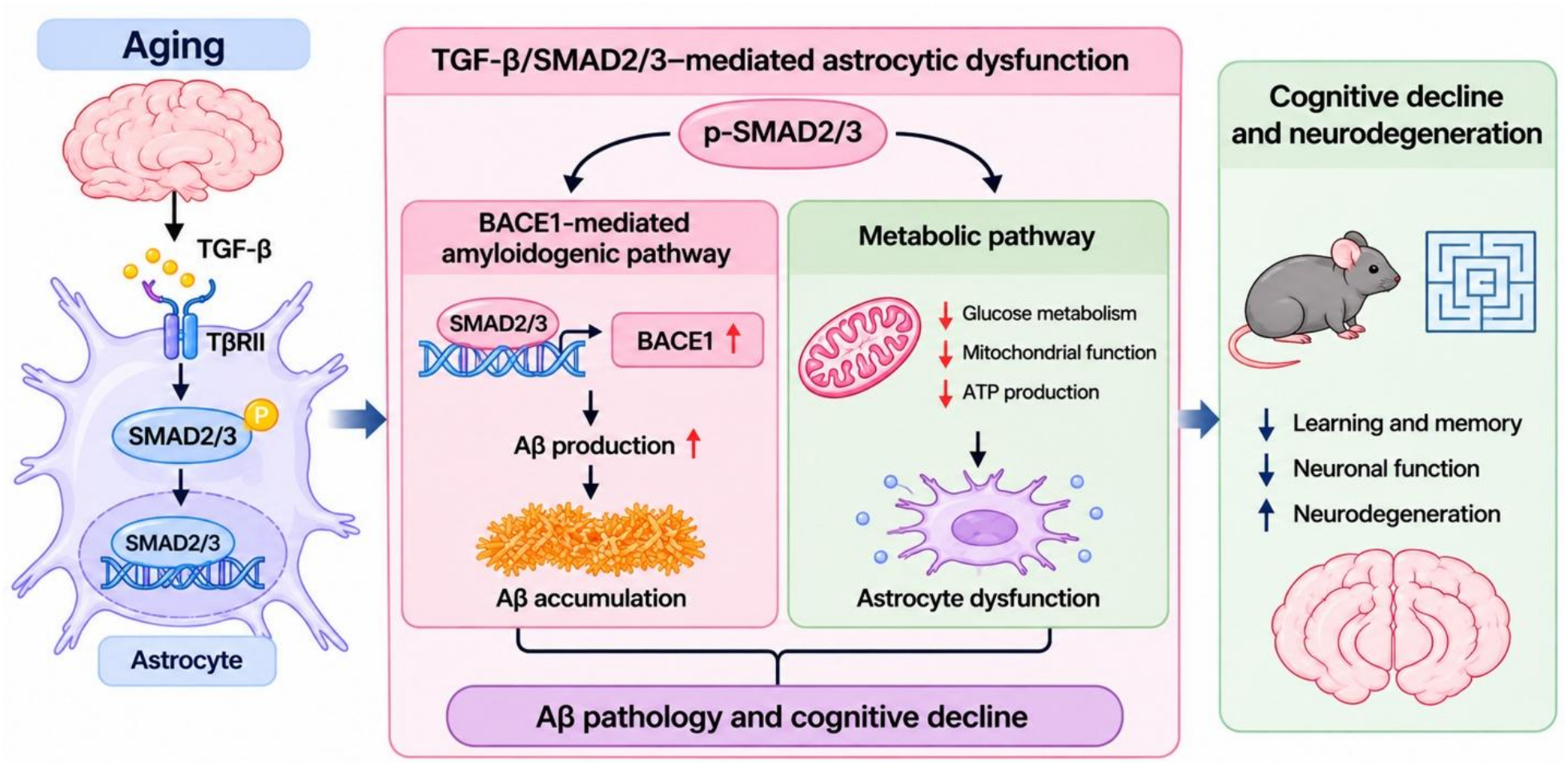
**Aging-induced TGF-β/TβRII signaling in astrocytes induces energy dysfunction and cognitive decline.** Aging-associated TGF-β activates astrocytic TβRII/SMAD2/3 signaling, promoting BACE1 expression and Aβ accumulation while impairing glucose metabolism, mitochondrial function, and ATP production. These amyloidogenic and metabolic alterations contribute to neuronal dysfunction, cognitive decline, and neurodegeneration.

